# Neutral 5-HT Alters Noncognate GPCR Communication Network via Membrane Allostericity and Disorder

**DOI:** 10.64898/2026.12.04.769444

**Authors:** Somdatta Paul, Pooja Sharma, Ananya Debnath

**Affiliations:** Department of Chemistry, IIT Jodhpur, Karwar, Jodhpur, 342039, Rajasthan, India

**Keywords:** Neutral Serotonin, GPCR, Y4R-PP, Brain Plasma Membrane, Contact Network, Allosteric Membrane, Molecular Dynamics Simulations

## Abstract

5-Hydroxytryptamine (5-HT; serotonin), an amphiphilic neurotransmitter, and the G-protein-coupled neuropeptide Y receptor type 4 (Y4R), bound to its cognate pancreatic polypeptide (PP) ligand, play important roles in cellular and neuronal signaling associated with appetite regulation and various mental disorders. To investigate how neutral 5-HT modulates receptor–ligand communication without a direct binding, we perform all-atom molecular dynamics (MD) simulations of Y4R–PP complex embedded in model asymmetric brain plasma membrane (BPM) at 310 K in the absence and presence of 5-HT at three concentrations. Y4R preferentially associates with phosphatidylserine (PS), whereas 5-HT predominantly localizes near phosphatidylethanolamine (PE), with enhanced PS association at intermediate concentrations. The PS–PE lipid-contact network undergoes non-monotonic remodeling, displaying connectivity for all concentrations except **50** mM. Cholesterol (CHOL) acts as an important lipid-lipid network connector. The network remodeling coincides with reduced lipid-chain order, increased area per lipid, and decreased bilayer thickness, indicating concentration-dependent membrane disordering. Concurrently, key non-covalent Y4R–PP interactions undergo substantial alterations at intermediate 5-HT concentrations, followed by partial recovery at the highest concentration. Weighted Implementation of Suboptimal Path analysis further reveals redistribution of intraprotein communication pathways. Collectively, our findings demonstrate that neutral 5-HT modulates noncognate GPCR communication through lipid-mediated membrane allostery and disorder. These findings offer a valuable reference for future investigations of charged neurotransmitter-mediated alterations in GPCR signaling through lipid-mediated allostery, highlighting membrane lipids as potential therapeutic targets for regulating receptor function.

## 1 Introduction

The functional behaviour of membrane proteins is closely associated with the molecular environment in which they operate. Among the different components of the cellular membrane, lipids play an important role in determining the structural and dynamic properties of embedded proteins. Their chemical diversity, molecular packing and preferential intermolecular associations generate a heterogeneous environment that can influence protein conformational equilibria and functional activity [1, 2]. In particular, the lateral organization of membrane lipids is governed by selective interactions among different lipid species, giving rise to transient regions with distinct physicochemical characteristics [3, 4]. These regions can influence the local environment surrounding membrane proteins and thereby contribute to the regulation of their biological functions. Consequently, understanding how changes in lipid organization affect membrane-protein communication is essential for developing a more comprehensive understanding of cellular signaling.

G protein-coupled receptors (GPCRs) represent an important class of membrane proteins responsible for translating extracellular chemical signals into intracellular responses. Their activation involves coordinated conformational rearrangements across multiple transmembrane helices, ultimately enabling interactions with intracellular signaling partners. Although ligand recognition is a primary determinant of receptor activation, the surrounding lipid environment can also influence the conformational landscape of GPCRs. Cholesterol, sphingolipids and phospholipids exhibit distinct interaction preferences with membrane proteins, potentially influencing receptor stability, membrane association and conformational dynamics [5, 6]. Furthermore, variations in membrane thickness, lateral packing, lipid acyl-chain ordering and mechanical properties can alter the energetic environment experienced by transmembrane helices [7, 8, 9]. These observations suggest that receptor activity is regulated not only by molecular recognition at specific binding sites but also by the organization and physical properties of the surrounding lipid matrix.

An additional dimension of membrane regulation arises from the ability of small biologically active molecules to interact directly with membrane lipids. Serotonin (5-hydroxytryptamine, 5-HT), an amphiphilic monoamine neurotransmitter, is conventionally associated with neuronal signaling through its cognate serotonin receptors [10, 11]. Serotonin resides in a protonated state in aqueous environment at physiological pH, owing to the relatively high pKa of its primary amino group (approximately 9.97–10.4) [12, 13]. However, its protonation state may be influenced by the local physicochemical environment. In particular, the low dielectric environment of the membrane has been proposed to favor the neutral form of serotonin, although this possibility remains as an assumption rather than definitive evidence of its protonation state within biological membranes [14]. Therefore, elucidating the interactions of neutral serotonin with the complex membrane environment is essential for establishing a molecular-level reference framework for interpreting the experimental observations. The interactions of serotonin with the lipid membrane suggest an additional mechanism through which it may influence cellular functions. The amphiphilic nature of serotonin enables its association with membrane-water interfacial regions, where interactions with lipid headgroups may influence the local organization and physical properties of the bilayer. Experimental investigations using fluorescence spectroscopy, atomic force microscopy and solid-state nuclear magnetic resonance have demonstrated that serotonin modifies membrane properties, including lipid ordering and membrane mechanical characteristics [15]. Particularly interesting is the observation that serotonin can influence the stability of the Y_4_R-pancreatic polypeptide (PP) complex, suggesting that its effects may extend beyond conventional serotonin-receptor signaling [15]. These findings raise the possibility that membrane-associated serotonin can influence the activity of other membrane proteins through alterations in their surrounding lipid environment.

To this end, AA MD simulations of transmembrane Y_4_ R-PP complex embedded in a heterogeneous brain plasma membrane [16, 17] at four different 5-HT concentrations at 310 K using the CHARMM36m force field. In the present study, we demonstrate how 5-HT contributes to the conserved lipid specificity of CHOL around the transmembrane region of the Y_4_R-PP complex, across different 5-HT concentrations. The lipid specificity of both 5-HT and the complex to CHOL drives concentration-dependent redistribution of the lipid network and induces structural disorder in the membrane. The redistribution of the lipid network is associated with alterations in the communication network of the embedded Y_4_R-PP complex. The results provide insights into the molecular mechanism by which 5-HT controls protein communication pathways without direct binding to the protein, but through the lipid network. The lipid-mediated, non-local regulation of intra-receptor communication pathways that can control its function through changes in the membrane order is referred to as membrane allosteric behavior. Our analyses support the idea of involvement of membrane allostericity in 5-HT regulated non cognate GPCR communication network relevant for its signaling pathway. This opens up the possibility of lipid-targeted drug discovery toward the next-generation precision therapeutics for a diverse set of mental disorders [18, 19, 20, 21].

Serotonin (5-HT) is modeled in its neutral form following the approach adopted by Bochicchio et al. [14]. The study suggests that the low-dielectric environment within the membrane may promote the neutral protonation state of serotonin. Furthermore, zeta-potential measurements of POPC/PSM/cholesterol vesicles reveal only modest changes upon serotonin incorporation, supporting the possibility of preferential membrane association by its uncharged form. These findings provided the rationale for adopting neutral serotonin in the present simulations to investigate its interactions with the brain plasma membrane and the associated lipid-mediated effects on the Y4R receptor. Nevertheless, this choice represents a modeling assumption, as serotonin is predominantly protonated in neutral aqueous solution and its protonation state within a complex membrane environment may depend on the local physicochemical conditions. The initial structure of the neuropeptide Y type 4 receptor (NPY_4_R) in complex with the pancreatic polypeptide (PP) ligand is obtained from the Protein Data Bank (PDB ID: 7X9C) [18]. The specific receptor-ligand complex required for this study is isolated from the heterotrimeric G protein present in the PDB. Any missing residues within the receptor structure are subsequently reconstructed utilizing the SWISS-MODEL homology modeling server [22]. The main core of the Y_4_R protein, as shown in Figure 1A 1, comprises a bundle of seven transmembrane (TM) helices (TM1–TM7) that span the hydrophobic lipid bilayer, physically connecting the extracellular environment to the cytosolic side. The receptor utilizes multiple flexible linkers, specifically the extracellular and cytosolic loops, to interconnect these TM domains. Additionally, the protein has a helix-8 (H8), which does not cross the membrane; it resides entirely within the aqueous cytosolic region, functioning as a primary interaction site for downstream cellular [18]. Additional structural features of Y_4_R include short *β*-sheet segments within the extracellular domain, an N-terminus, and a C-terminus, which reside outside the transmembrane region and are solvated in water. The Y_4_R includes a short *β*-sheet segment that is located within the extracellular domain. The cognate ligand, PP, is composed of a central *α*-helix (A1) and unstructured N and C termini that interact predominantly with the extracellular-facing vestibule of the transmembrane pocket. Consistent with the literature, it is known that the top of the TM2, TM6, and TM7 are the preferred binding pocket for the PP ligand [23]. The membrane is designed to mimic the lipid composition of the human brain plasma membrane (BPM), as previously established by Ingólfsson [17, 16]. The asymmetric bilayer comprises a heterogeneous mixture of eight lipid species. The percentage of lipids in both leaflets is mentioned in Figure 1 C. CHOL is the most abundant lipid in both leaflets, followed by POPC, PE, PS, CER, and SM. A small percentage of PIP2 lipid is present only in the leaflet facing the cytosolic side. PS is present only in the same leaflet. CER is only present in the other leaflet. The lipid heterogeneity is also noticeable from the Figure 1 D-F. The receptor-ligand transmembrane Y_4_R-PP complex is embedded into this asymmetric plasma membrane model using the CHARMM-GUI Membrane Builder [24]. The protein-ligand embedded membrane is then solvated with 23, 352 TIP4P/2005 [25] water molecules and neutralized with 44 KCl. To systematically investigate the concentration-dependent effects of the 5-HT, four distinct bilayers are referred to as: S1 (0 mM, control), S2 (6 mM), S3 (50 mM), and S4 (110 mM) (see Table 1). To compare our results with the experiment performed earlier [26], where *>* 100 mM is referred to as physiological concentration, 110 mM is chosen. A lower concentration of 6 mM is selected based on literature evidence showing that 5-HT acts as an allosteric modulator at this level [15]. To justify the selection of both high and low concentrations and to capture concentration-dependent effects, an intermediate concentration of 50 mM is also included. This approach allows us to systematically examine how varying 5-HT concentrations influence the properties of the brain plasma membrane.

**Fig. 1.**
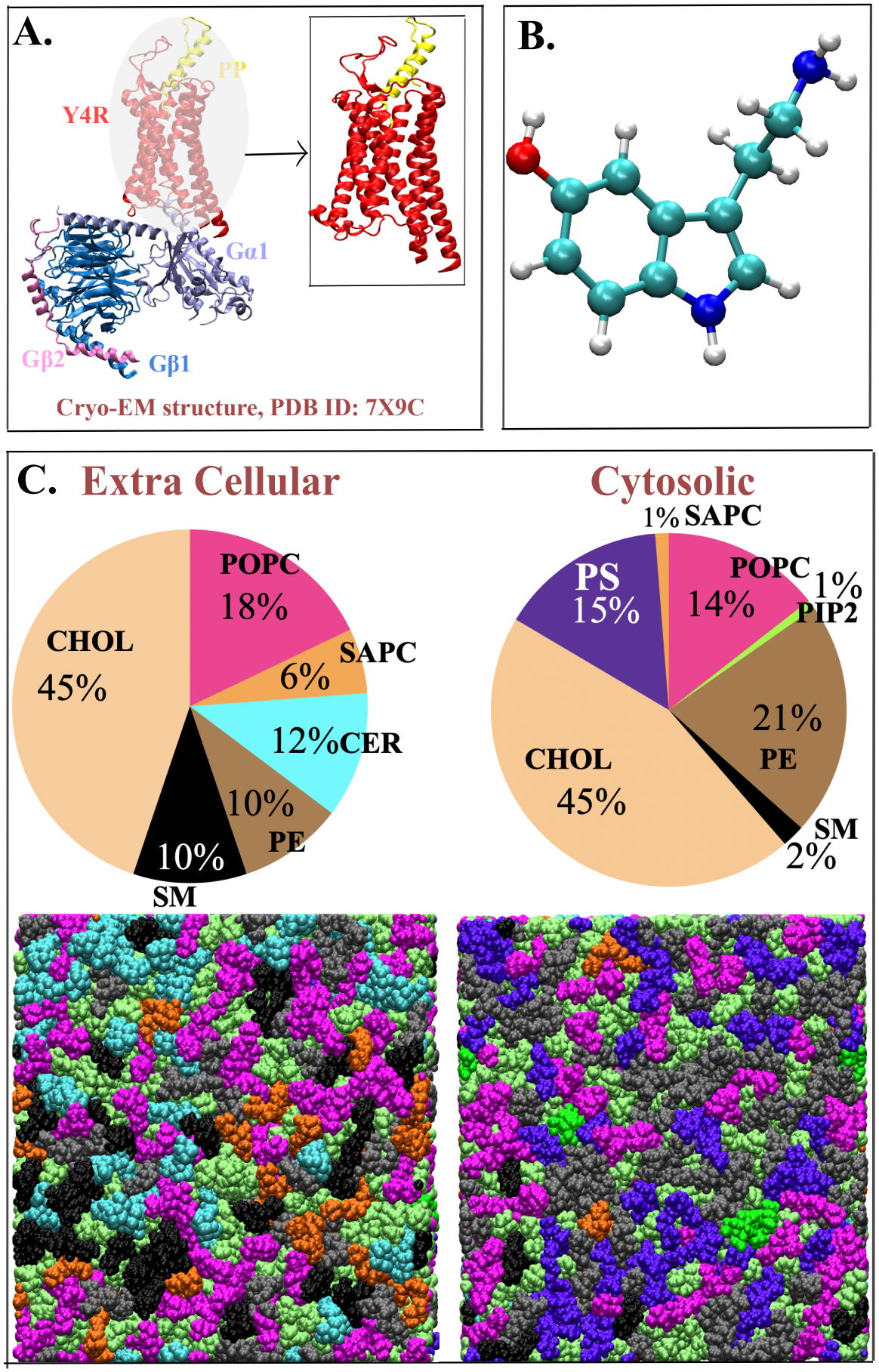
Structural representation of the Y4R–PP complex, serotonin, and brain plasma membrane (BPM) composition. (A) Cryo-electron microscopy (Cryo-EM) structure of the neuropeptide Y4 receptor (Y4R) bound to pancreatic polypeptide (PP) and the heterotrimeric G protein complex (G*α*, G*β*1, and G*β*2) (PDB ID: 7X9C). The inset highlights the Y4R–PP complex used in the study following removal of the G protein. (B) Chemical structure of serotonin (5-HT) in its neutral form. (C) Percentage distributions of the major lipid species of the extracellular and cytosolic leaflets of the model brain plasma membrane, represented as. The corresponding molecular representations of the extracellular (left) and cytosolic (right) leaflets illustrate the heterogeneous lateral distribution of lipids within the membrane. The leaflet compositions are based on the respective lipid distributions used to construct the BPM model [16] Color code: POPC:magenta, SAPC: magenta, SM: black, CHOL: lime, CER: cyan, PS: violet, PE: ochre, PIP2: green.

**Table 1.** Summary of simulated systems of the brain plasma membrane (BPM) with a total simulation time of 2.0347 *µ*s.

| **System** | **Composition** | **5-HT** | **No.** | **Box (nm)** |  |  | **NPT** | **NVT** |
|  |  | **(mM)** | **5-HT** | x | y | z | (ns) | (ns) |
|---|---|---|---|---|---|---|---|---|
| S1 | BPM + Protein | 0 | 0 | 10.75 | 10.75 | 10.30 | 504.1 | 5.3 |
| S2 | BPM + Protein + 5-HT | 6 | 7 | 10.66 | 10.66 | 10.36 | 500 | 5.1 |
| S3 | BPM + Protein + 5-HT | 50 | 57 | 10.69 | 10.69 | 10.26 | 500 | 10.1 |
| S4 | BPM + Protein + 5-HT | 110 | 156 | 10.84 | 10.84 | 10.45 | 500 | 10.1 |

## 2 Results and Discussion

### 2.1 5-HT prefers to stay near the lipid head groups for all concentrations

The final configurations of the production runs of S1-S4 are shown in Figure 2. For all concentrations, 5-HT is located at the lipid-water interface or in the aqueous phase. To characterize the exact location of 5-HT in S2-S4, density profiles have been analyzed along the bilayer normal and shown in Figure 3. The peaks of the density distributions of 5-HT and most of the lipid heads share similar locations (Figure3). 5-HT, preferentially localizes near the lipid headgroups rather than penetrating deeply into the hydrophobic core of the membrane. Such positioning is consistent with the amphiphilic character of 5-HT which enables it to interact with both lipid headgroups and the aqueous environment in simulation. The protein density spans across the hydrophobic region of the bilayer, confirming that it is transmembrane in nature and is stably inserted within the lipid environment. The ligand density strongly overlaps with that of the extracellular part of the protein that resides in the extracellular side of the bilayer. This suggests favorable interactions of the ligand with the protein and the water molecules.

**Fig. 2.**
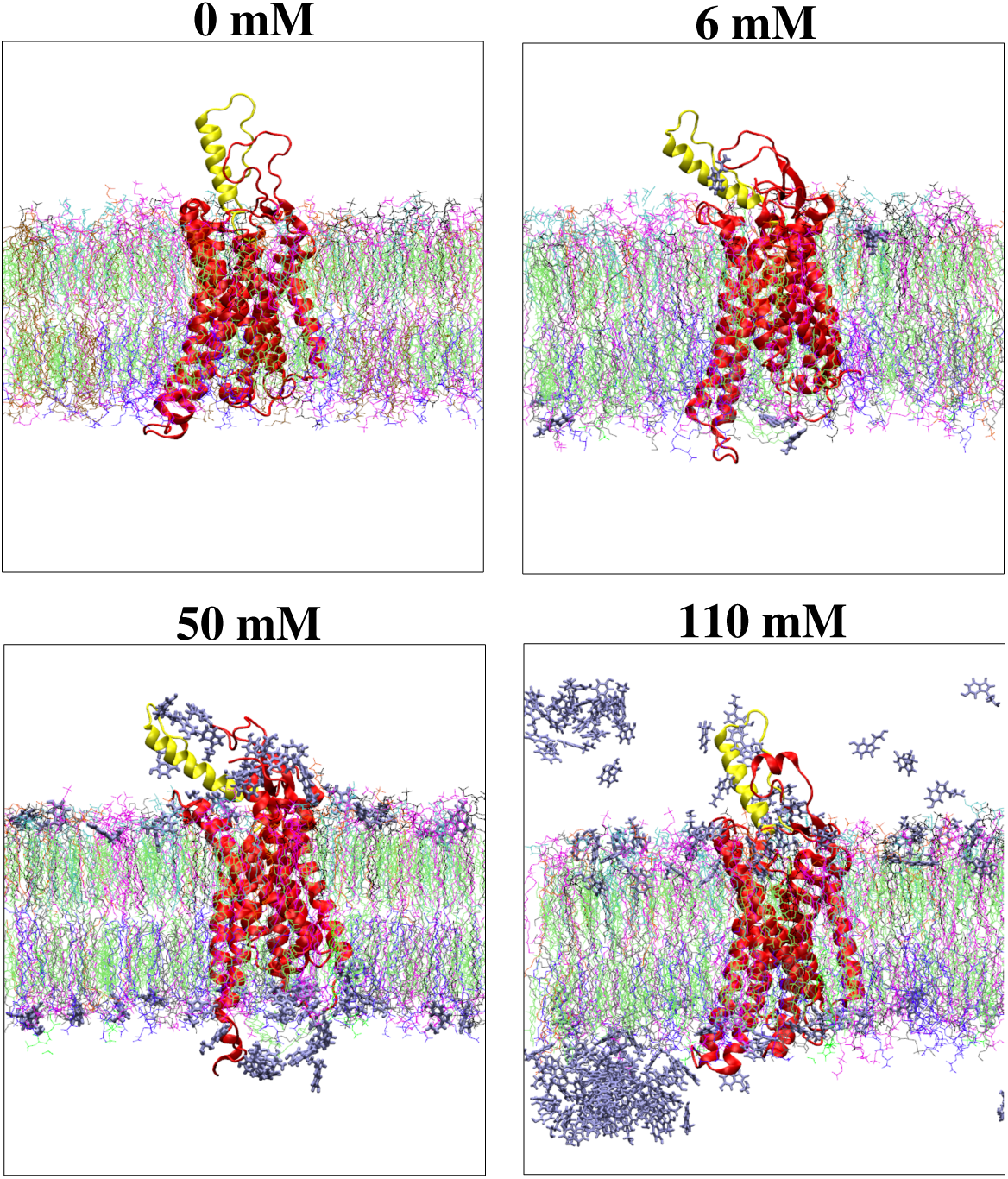
Final snapshots of the Y_4_R-PP complex embedded in the brain plasma membrane across four different 5-HT concentrations. Color code and representation: Y_4_R: red, new-cartoon representation; bound PP ligand: yellow, new-cartoon; 5-HT:iceblue, licorice, TIP4P/2005 water molecules and neutralizing ions are not shown for visual clarity. The snapshots illustrate the concentration-dependent partitioning and preferential accumulation of 5-HT from S1-S4 at the lipid–water interfacial regions.

**Fig. 3.**
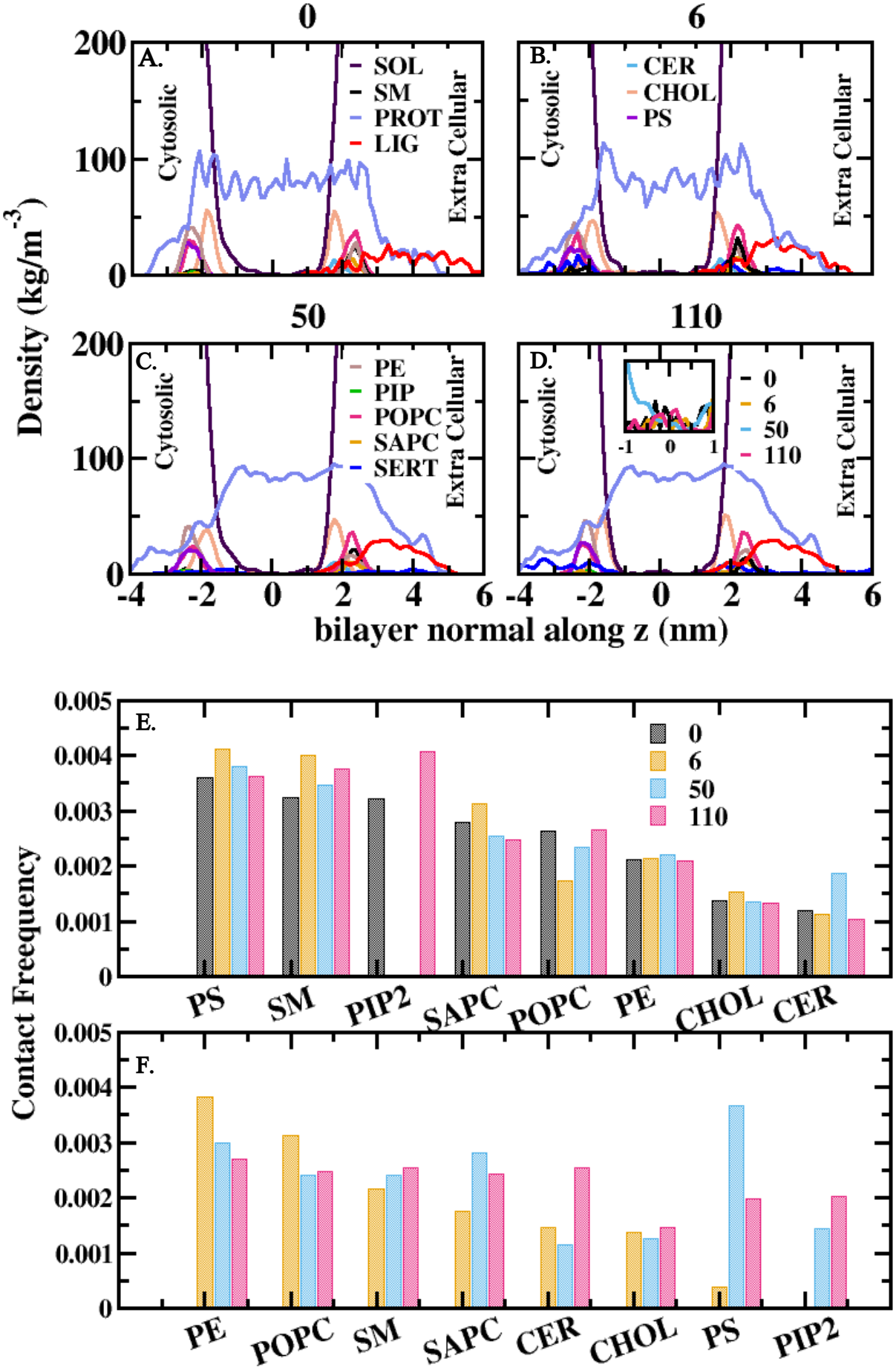
Concentration-dependent density profiles and contact analyses of the system. (A-D) Density profiles computed along the bilayer normal (z-axis) for systems containing S1, S2, S3, and S4. The profiles illustrate the spatial distribution and membrane partitioning of the protein (PROT), solvent (SOL), 5-HT (SERT), and diverse lipid species across the cytosolic and extracellular leaflets. The inset in the 110 mM panel highlights the local water density in the hydrophobic core across the varying 5-HT concentrations. (E) Protein–lipid contact frequency across lipid types. (F) 5-HT–lipid contact frequency from 0 mM to 110 mM concentration-dependent shift.

With increasing concentrations of 5-HT from 0 mM to 110 mM, noticeable changes occur in the density profiles of both the protein and lipid components. The protein density becomes broader and slightly redistributed, which indicates that at higher 5-HT concentrations, 5-HT perturbs the local membrane environment and may influence protein conformation. The lipid density profiles exhibit variations in peak intensity and width, especially from 0 to 110 mM, suggesting changes in lipid packing and membrane ordering. The inset in Figure3 shows slight penetration of water into the hydrophobic core through the transmembrane protein channel, indicating transient hydration near the protein.

### 2.2 Preferential Association of Y4R with PS and PIP22 Contrasts with the Zwitterionic Lipid Preference of Serotonin

To further characterize the lipid preferences of Y4R and their possible modulation by serotonin (5-HT), protein–lipid and serotonin–lipid contact frequencies per respective lipid type are evaluated across the different serotonin concentrations (Figure 3E-F). The protein–lipid contact profile (Figure 3E) reveals a preferential association of Y4R with anionic lipids, particularly PS and PIP22, along with sphingomyelin (SM). PS exhibits consistently high contact frequencies across all concentrations, with a modest increase at 6 mM 5-HT. Similarly, SM maintains substantial contacts with the receptor, although moderate concentration-dependent variations are observed. PIP22 also exhibits appreciable contacts with Y4R, with a particularly pronounced increase at 110 mM. However, PIP22 does not have any contact with the receptor for the intermediate 5-HT concentrations. In contrast, CHOL and CER exhibit comparatively lower contact frequencies, while POPC shows a moderate increase with increasing 5-HT concentration. Notably, SAPC contacts remain relatively stable, whereas PE exhibits minimal variation across the investigated concentrations. Overall, the protein–lipid contact profile suggests that the local lipid environment of Y4R is largely maintained upon serotonin addition, although specific lipid species exhibit concentration-dependent changes, particularly at higher serotonin concentrations. The serotonin–lipid contact frequencies (Figure 4F) reveal a distinct lipid association pattern. At 6 mM, neutral 5-HT exhibits its highest contact frequency with PE, followed by POPC and SM, indicating a preference for zwitterionic phospholipids. Contacts with SAPC and CER are comparatively lower, while PS and PIP22 exhibit the least association. At 50 mM, the contact profile undergoes a redistribution, with increased interactions involving SAPC and a particularly pronounced increase in PS contacts. PIP22 contacts also increase relative to those at 6 mM. At 110 mM, serotonin exhibits increased contacts with SM and CER, whereas PE and POPC contacts decrease compared with their values at lower concentrations. Interestingly, PS and PIP22 maintain appreciable contacts at this concentration, although their frequencies remain below the maximum observed for individual lipid species at 50 mM. CHOL exhibits relatively low and stable contact frequencies across all three serotonin-containing systems. The comparison of protein–lipid and serotonin–lipid contact frequencies therefore suggests that Y4R and neutral 5-HT exhibit partially distinct lipid association patterns. While Y4R maintains relatively strong contacts with PS, SM, and PIP22, neutral 5-HT preferentially associates with zwitterionic phospholipids, particularly PE and POPC, at 6 mM. Increasing serotonin concentration modifies this preference, promoting greater interactions with anionic lipids, particularly PS, as well as SAPC and PIP22 at 50 mM. At 110 mM, the increased association with SM and CER indicates a further redistribution of serotonin–lipid contacts. These observations suggest that serotonin concentration influences the lipid species sampled within its local environment, potentially modifying the distribution of lipid interactions within the membrane without necessarily producing an equivalent alteration in the receptor’s lipid-contact profile.

**Fig. 4.**
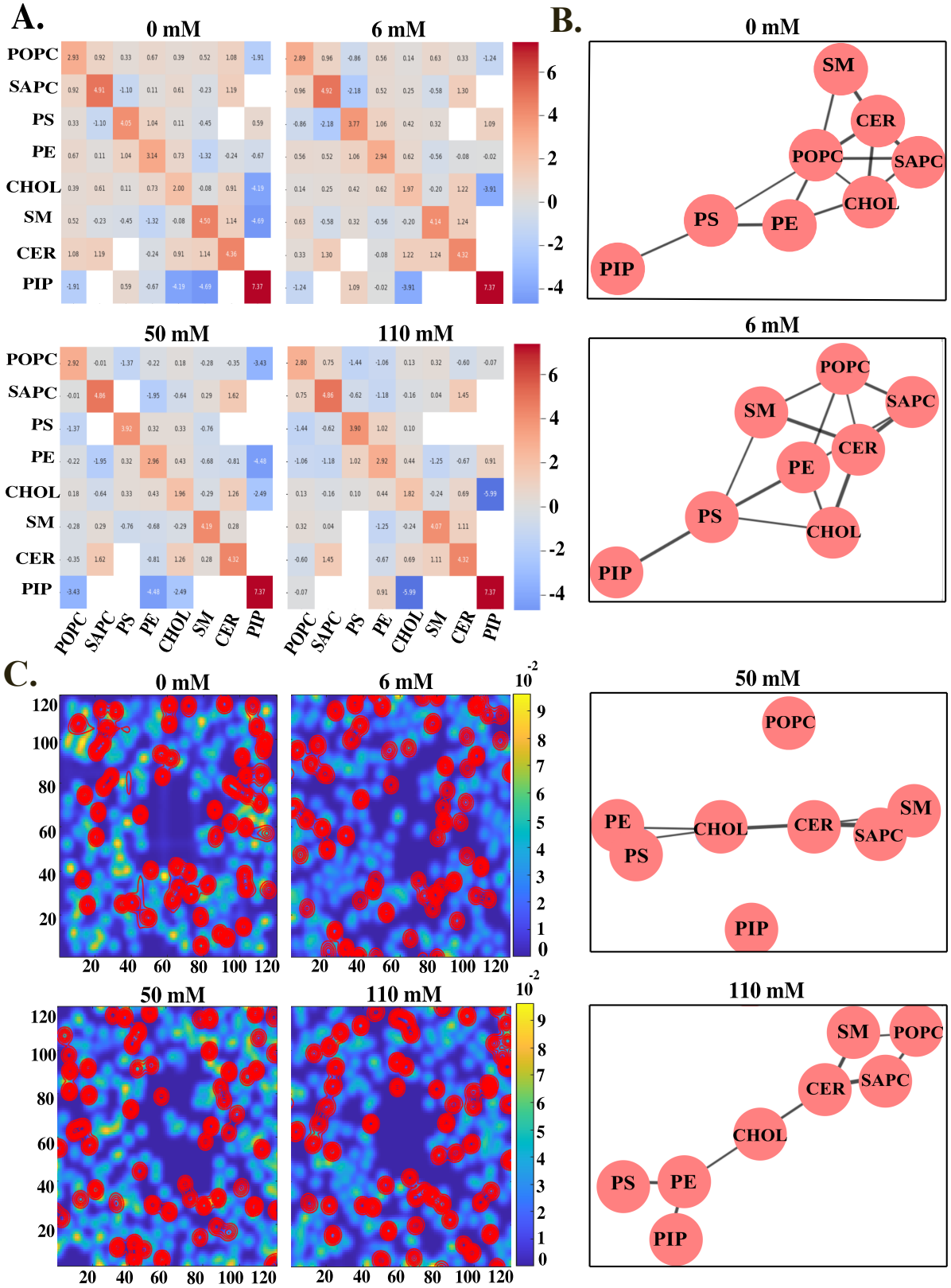
5-HT-induced modulation of lipid-lipid contact and networks and spatial domain organization. (A) Pairwise lipid-lipid enrichment heatmaps illustrating the interaction matrix across varying 5-HT concentrations. The color scale quantifies the relative enrichment (red, positive values) versus depletion (blue, negative values) of specific lipid contacts. (B) Network analysis of lipid-lipid communication pathways. Nodes represent distinct lipid species, while edges indicate pairwise contact probabilities. The graphs demonstrate a distinct, concentration-dependent structural shift from a highly cohesive, complex interaction network to a substantially less connected, simplified connection. Fundamentally highlighting the effect of 5-HT to attenuate membrane organization.(C) Two-dimensional surface density maps to show the lateral spatial distribution of CHOL on the membrane. The red blobs: SM and CER microdomains.

### 2.3 Serotonin Induces Non-Monotonic Remodeling of Lipid Associations and Network Connectivity

To investigate how neutral serotonin (5-HT) influences the lateral organization of the membrane, pairwise lipid enrichment analysis is performed across all four simulated systems (0, 6, 50, and 110 mM; Figure 4A). The enrichment matrices, expressed on a log_2_ scale, reveal concentration-dependent changes in the association patterns among different lipid species. A value of zero represents random mixing based on the bulk membrane composition, whereas positive and negative values indicate preferential association and spatial depletion, respectively. In the absence of 5-HT, CER exhibits favorable associations with several lipid species, including POPC, SAPC, CHOL, and SM, while PS–PE also displays positive enrichment. In contrast, PIP2 exhibits pronounced negative enrichment with CHOL and SM, indicating a distinct lateral association pattern. Upon the addition of 5-HT (6 mM), several favorable associations are retained or strengthened, including POPC–SAPC, PS–PE, SAPC–CER, CHOL–CER, and SM–CER. Additionally, positive enrichment between PS and PIP2 is observed. These results indicate that low 5-HT concentration selectively modifies lipid–lipid associations while retaining several favorable interactions among different lipid species.

A more pronounced reorganization of lipid associations occurs at 50 mM 5-HT. Several interactions exhibit substantial weakening or reversal, most notably SAPC–PE, which changes from positive enrichment at 6 mM (+0.52) to negative enrichment at 50 mM (−1.95). Similarly, POPC–SAPC becomes nearly neutral, while POPC–PS and SAPC–CHOL exhibit negative enrichment. Furthermore, PIP2 displays pronounced negative enrichment with POPC, PE, and CHOL. Nevertheless, CER-associated interactions, particularly SAPC–CER and CHOL–CER, remain favorably enriched. At 110 mM, the enrichment pattern undergoes further reorganization rather than showing a progressive loss of favorable interactions. POPC–SAPC and PS–PE regain positive enrichment, while SM–CER becomes more favorably associated. Interestingly, PE–PIP2 changes from strongly negative enrichment at 50 mM (−4.48) to positive enrichment at 110 mM (+0.91), whereas CHOL–PIP2 exhibits an even stronger negative enrichment (−5.99). Notably, CHOL–CER enrichment decreases from +1.26 at 50 mM to +0.69 at 110 mM, while remaining positive. Together, these observations indicate that 5-HT induces selective and non-monotonic changes in lipid–lipid associations, with a distinct interaction pattern emerging at each concentration.

To examine how these changes in pairwise enrichment translate into the overall organization of the lipid matrix, enrichment-derived lipid interaction networks are constructed (Figure 4C). At 6 mM, the network exhibits relatively extensive connectivity, involving CER, CHOL, SM, SAPC, and POPC, with additional connections involving PE and PS, whereas PIP2 occupies a peripheral position. At 50 mM, the network undergoes a pronounced topological simplification, with POPC and PIP2 becoming isolated from the remaining connected component. The residual network comprises PE, PS, CHOL, CER, SAPC, and SM, indicating a reduction in network connectivity and a less interconnected lipid association architecture. This observation is consistent with the weakening or reversal of several pairwise enrichment interactions at this concentration. Interestingly, at 110 mM, the network exhibits a distinct reorganization rather than a further progressive loss of connectivity. CHOL connects the PS–PE-associated region with the CER–SAPC–SM–POPC-associated region, while PIP2 becomes connected to PE. This arrangement indicates partial topological reorganization, although the network does not simply recover its 6 mM architecture. Thus, the network analysis reveals a non-monotonic response to increasing 5-HT concentration, characterized by reduced network connectivity at 50 mM and the emergence of a distinct interaction architecture at 110 mM.

The spatial consequences of these changes are further examined through lateral surface-density distributions (Figure 4B). The control membrane exhibits a heterogeneous distribution of localized density hotspots, reflecting the non-uniform lateral organization of the mixed lipid bilayer. Furthermore, the two-dimensional lateral surface-density distributions reveal localized regions of elevated lipid density and soft channel-like arrangements within the bilayer. These features suggest the formation of transient, laterally heterogeneous lipid environments that may facilitate preferential lipid association and redistribution. Upon serotonin addition, the spatial distribution of these hotspots undergoes concentration-dependent rearrangement. At 6 mM, the heterogeneous density distribution is largely retained, consistent with the relatively interconnected lipid association network. At 50 mM, substantial changes in the spatial distribution of density hotspots accompany the pronounced simplification of the lipid interaction network, suggesting an alteration in the lateral organization of the membrane. At 110 mM, the density distribution undergoes further rearrangement, consistent with the emergence of a distinct lipid interaction architecture involving CHOL-mediated connections. These observations provide complementary spatial evidence that changes in pairwise lipid associations are accompanied by modifications in the lateral organization of the membrane.

Collectively, the enrichment matrices, lipid interaction networks, and lateral surface-density distributions indicate that neutral serotonin induces a concentration-dependent and non-monotonic reorganization of the membrane lipid matrix. The pronounced reduction in network connectivity at 50 mM suggests a less interconnected lipid association architecture, potentially reflecting increased lateral heterogeneity. At 110 mM, the emergence of a distinct CHOL-connected network indicates partial topological reorganization rather than a progressive loss of membrane organization. Importantly, these findings suggest that serotonin does not uniformly disrupt lipid–lipid interactions but instead selectively redistributes lipid associations, thereby modulating the lateral connectivity of the membrane. Such changes may contribute to the reorganization of the lipid environment surrounding Y4R and provide a potential route for membrane-mediated modulation of receptor-associated lipid organization.

### 2.4 5-HT induces lipid-acyl chain disorder

Since the asymmetric plasma membrane comprises structurally diverse lipid species, 5-HT exerts differential effects on their respective local environments. To quantitatively assess how these specific structural modulations affect the lipids, order parameters are calculated for individual lipid types. The Figure 5A reveals that SM, CER, and POPC exhibit the highest degree of acyl chain ordering compared to the other membrane lipids. These specific lipids play a vital role in establishing contact networks within the bilayer. Notably, SM and CER tend to associate to form a highly ordered domain. The order parameters for these highly organized lipid species undergo a pronounced, concentration-dependent decrease with the progressive introduction of 5-HT. A leaflet-wise decomposition of the data further demonstrates that this reduction in acyl chain ordering occurs consistently across both the leaflets on extracellular and cytosolic sides, directly mirroring the overall systemic trend, which is shown in Figure 5 A last panel. Aligning with the findings from the network analysis, these sequential reductions in the lipid order parameters confirm that the accumulation of 5-HT disrupts the specialized SM-CER microdomains, resulting in the formation of a soft channel-like structure. By embedding with these regions, 5-HT induces widespread structural disorder, thereby effectively attenuating the cohesive complexity and rigidity of the membrane. Previous solid-state ^2^H NMR (Deuterium Nuclear Magnetic Resonance) and atomic force microscopy (AFM) studies report that the addition of 5-HT to a model POPC membrane reduces the order parameter of the lipid acyl chains and decreases membrane stiffness, which is consistent with our current findings [15].

**Fig. 5.**
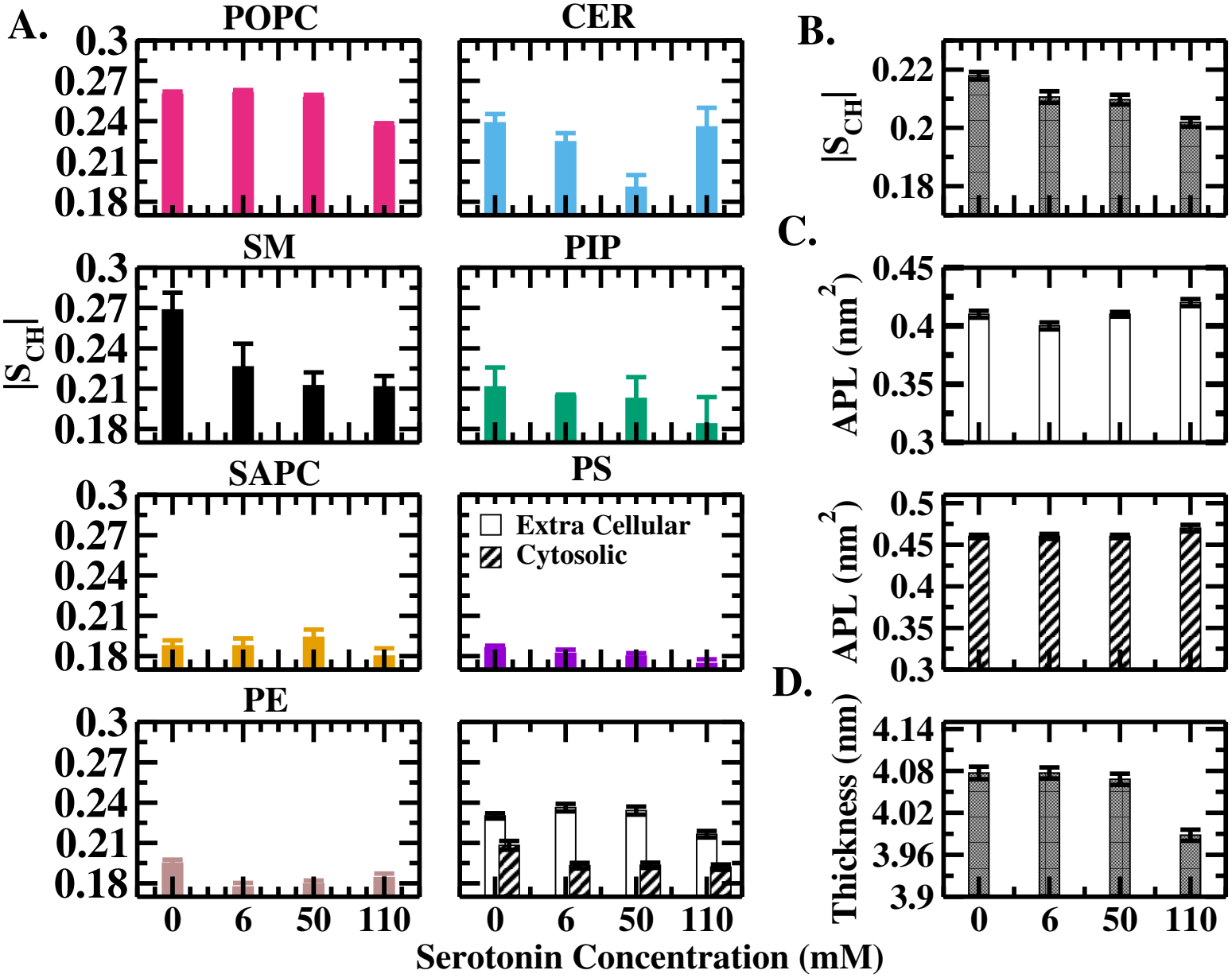
5-HT-induced alterations in the structural properties of the brain plasma membrane. (A) Average lipid acyl chain order parameters calculated for individual lipid species (POPC, SM, SAPC, PE, CER, PIP2, and PS) across varying 5-HT concentrations and the average order parameter of both leaflets facing extracellular cytosolic sides. The data highlight specific localized disordering, particularly within the SM and CER populations. (B) Average lipid order parameter of the membrane for both leaflets. (C) Average Area Per Lipid (APL) computed independently for both leaflets. The steady increase in APL with escalating 5-HT concentration indicates lateral expansion and a loosening of lipid packing. (D) Bilayer thickness across different 5-HT concentrations, membrane thinning effect directly associated with 5-HT intercalation and membrane fluidity.

**Fig. 6.**
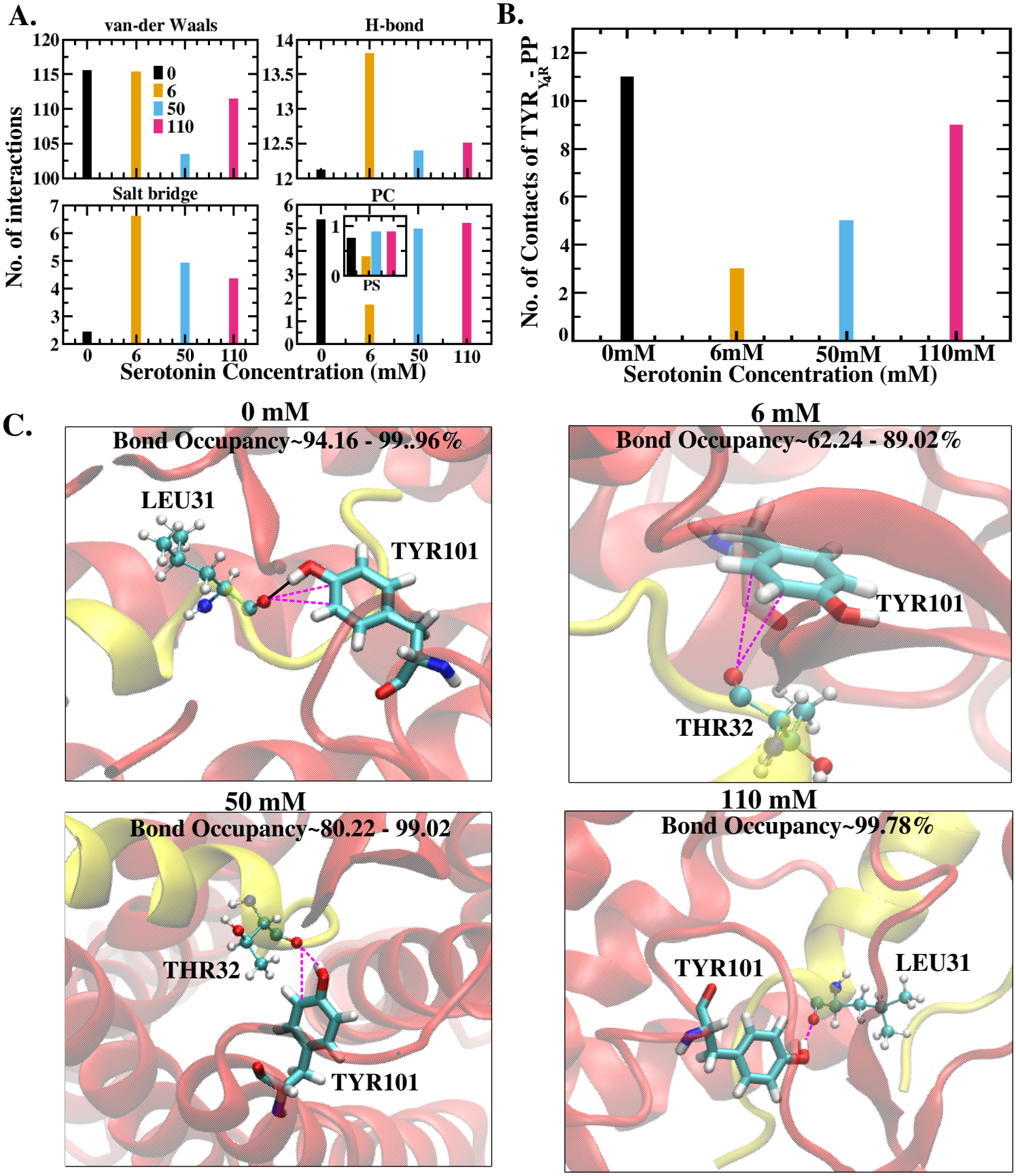
Analysis of concentration-dependent non-covalent contacts between the Y_4_R-PP complex. (A) Number of stable non-covalent contacts (van-der Waals, H-bond, salt bridge, Pi-cation and Pi-stacking) for all bilayers. (B) The total number of stable non-covalent contacts between the key residue TYR101 of the Y_4_R receptor and the PP ligand, showing that S2, S3, and S4 have less number of contacts compared to S1. (C) Structural representation and bond occupancy percentages for the TYR101 binding pocket for all bilayers. At 0 mM (S1), TYR101 exhibits *∼* 94.16%–99.96% of total occupancy with LEU31. Increasing concentrations (6 *−* 50 mM) induce a reoriented binding pocket towards THR32 with significantly lesser occupancy. At 110 mM, TYR101 remakes the contact with LEU31. Color code: Dashed magenta line: vdW; Black solid line:h-bond

### 2.5 5-HT increases the area per lipid and decreases the thickness

While the previous analysis establishes that 5-HT actively modulates local membrane properties, the area per lipid (APL) quantifies the magnitude of this 5-HT induced structural alterations in the membrane. Initially, a comparative analysis between the pure brain plasma membrane from the literature [17] and the protein-embedded control system (S1) is conducted. The average area per lipid (APL) for the pure brain plasma membrane [16, 17] is 0.480 ± 0.001 nm^2^, whereas upon incorporation of the transmembrane protein, the APL decreases to 0.435 ± 0.002 nm^2^. The incorporation of the transmembrane protein decreases the average APL. Such a reduction indicates a tighter lateral packing of the lipid molecules around the protein core, which is consistent with the characteristic ordering effects typically exerted by transmembrane domains. However, upon the incorporation of 5-HT, this structural rigidity is significantly disrupted 5 B. As the concentration of 5-HT increases, the APL values for both the leaflets facing extracellular and cytosolic sides exhibit a consistent increase compared to the control system, indicating the bilayer transitions into a more fluidic phase. This is in agreement with the reduction in thickness of the membrane (Figure 5) D. Density profiles establish that 5-HT preferentially localizes at the membrane–water interface. The neurotransmitter, 5-HT, effectively acts as a molecular spacer between the lipid headgroups, as evident from the three-dimensional radial distribution function of the lipid head and 5-HT with respect to the lipid head Figure S2 of the SI. By physically intercalating among the polar heads, 5-HT disrupts the established lipid-lipid lateral interactions, expands the available area per lipid, and softens the overall membrane.

### 2.6 5-HT attenuates protein-ligand non-covalent contacts

Getcontacts analysis identifies all the non-covalent contacts between Y_4_R and PP that dynamically stabilize the protein-ligand interface. Evaluation of the vdW interactions, which dictate the shape complementarity and structural packing of the ligand within the binding pocket of the protein, reveals a concentration-dependent perturbation. While robust vdW contacts are maintained at 0 and 6 mM, a pronounced depletion occurs at 50 mM, followed by a partial, non-native recovery at 110 mM. The significant reduction in the number of van der Waals (vdW) contacts at 50 mM demonstrates that 5-HT-induced membrane fluidization indirectly disrupts the structural integrity of the binding pocket. By physically intercalating among the lipid headgroups and acting as a molecular spacer, 5-HT expands the lipid matrix that alters the native mechanical pressure exerted on the transmembrane helices. This lateral relaxation induces subtle conformational shifts, structurally distorting the binding pocket. As a result, the coordinating residues are pulled away from the PP ligand, directly causing the observed loss in vdW contacts. At 6 mM concentration, the system experiences a distinct spike in the number of hydrogen bonds compared to the reference bilayer without 5-HT. With increasing concentration, H-bonds do not follow a monotonic change. Alongside, salt bridges are the strongest at 6 mM, indicating the existence of a few stable ionic contacts. The numbers drop off at higher concentrations as the stabilizing bridges are disrupted. *π*-cation and *π*-stacking aromatic interactions are strong for the reference bilayer (0 mM), which helps to lock the ligand in place; however, at 6 mM these contacts significantly reduce, and the contacts reappear. Since the VDW contacts are significantly higher than the other contacts, these interactions primarily contribute to the stability of Y_4_R-PP complex. Overall, TYR101 of the Y_4_R has the highest number of stable contacts with the PP ligand at 0 mM and therefore acts as the key binding residue of the protein. The same residue is reported as the primary binding residue in the earlier studies from combined analysis of double cycle mutagenesis assays and modeling from available crystal structures [23]. Upon the addition of 5-HT, the number reduces due to the conformational changes of the complex. Although the contacts partially recover with a higher concentration of 5-HT, they are lower than that in 0 mM, indicating a less stable complex.

As shown in Figure6 C, TYR101 of the protein in the 0 mM exhibits the maximum number of stable contacts with the LEU31 of the PP ligand, supported by the % of the total occupancy (as mentioned in the Figure). Previous studies showed too that LEU31 is the critical binding residue of the PP ligand [27, 23]. For 6 − 50 mM, a significant reduction in % of the total occupancy is observed. This correlates with a structural shift where TYR101 is away from LEU31 to form a transient, lower-occupancy contact with a different residue, THR32. Although the % of the total TYR101-LEU31 occupancy is partially recovered for the 110 mM concentration, it is lower than the native occupancy, indicating that the protein-ligand complex is less stable in the presence of 5-HT.

### 2.7 5-HT induces alteration in protein signaling pathways responsible for its function

To map the signaling pathway within the Y_4_R-PP complex, the WISP analysis is employed. The primary binding residue, TYR101, which establishes the highest frequency of atomic contacts with the PP ligand [23], is designated as the signal source. On the other hand, ASP289, located in the extracellular linker region of the transmembrane helix (TM6), known to be a critical functional site for receptor activation [28], is defined as the signal sink. Node degeneracy identifies the most frequently utilized residues across all optimal and suboptimal pathways. Thus, the high node degeneracy of a residue indicates its high contribution to the signaling path. In the control system, 5-HT-free state (S1), the signal propagates from the PP-ligand binding residue of the protein (source, TYR101) to its functional residue (sink, ASP289), through a highly coordinated internal communication pathway. In this path, VAL45, VAL53, LEU97, VAL100, and LEU281 (shown in Figure 7A (left side)) have high node degeneracy and therefore act as the primary contributing residues that physically stabilize the signaling across the Y_4_*R* protein, representing the natural, highly efficient signaling mechanism of the native receptor.

**Fig. 7.**
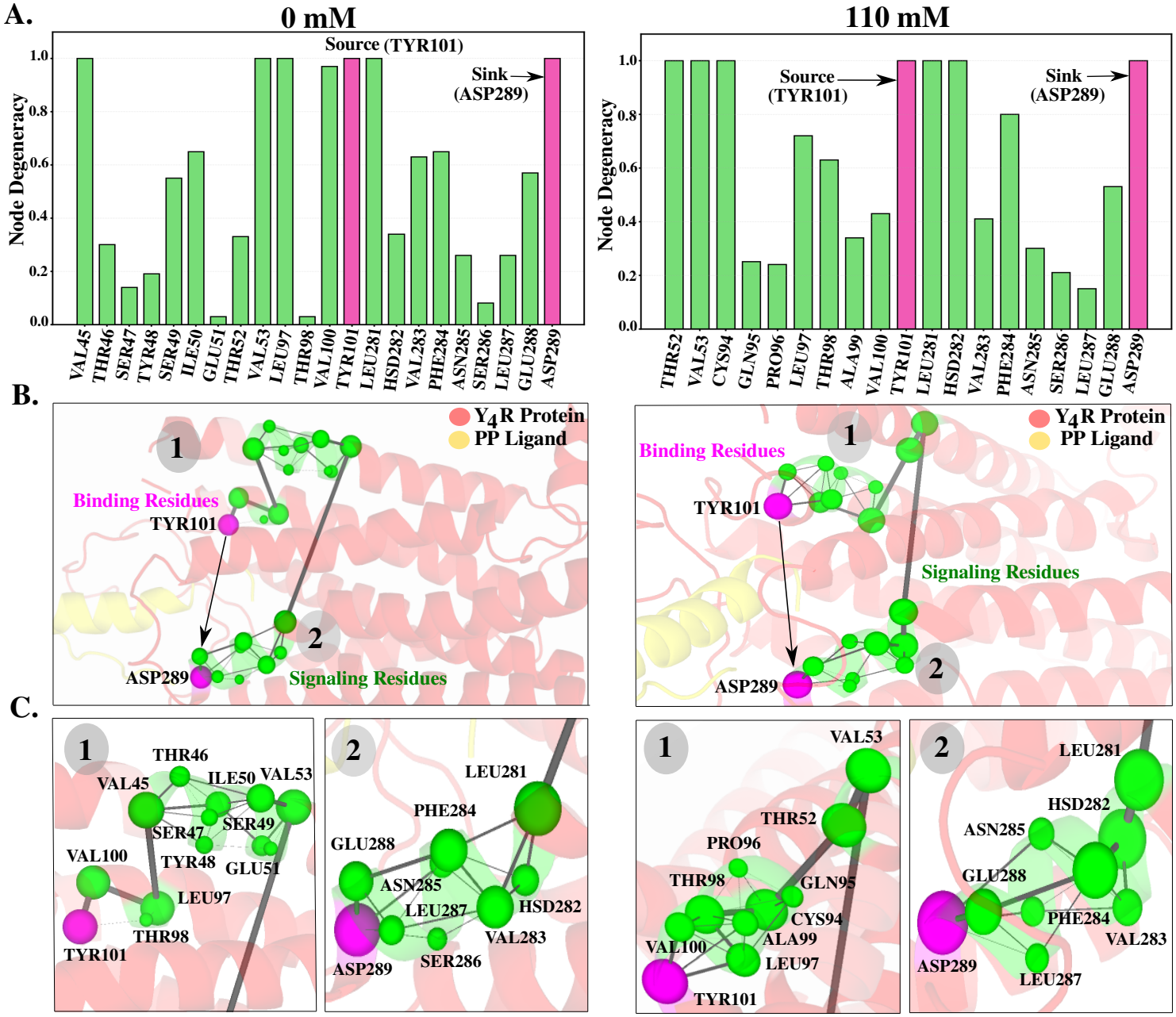
5-HT-induced reconfiguration of the allosteric signaling pathways in the Y_4_R-PP complex. Weighted Implementation of Suboptimal Paths (WISP) analysis is shown for S1 (0 mM, left) and S4 (110 mM, right). (A) Node degeneracy plots showing the frequency of residue involvement in communication pathways connecting the ligand-binding region (source: TYR101) to the functional region (sink: ASP289). The principal high-degeneracy residues exhibit a redistribution between the two systems. (B) Three-dimensional structural representations of the optimal and suboptimal communication pathways across the receptor, illustrating changes in their spatial organization. (C) Magnified views of the local structural hubs (Regions 1 and 2), highlighting the reorganization of residues involved in intraprotein communication. Color code: green, signaling residues; magenta, source and sink residues.

As the 5-HT concentration increases to the maximum value (110 mM in S4), a profound rewiring of the extracellular signaling pathway is observed (Figure 7 A right side). Driven by the 5-HT-induced softening of the surrounding lipid matrix (Figure4A), the transmembrane helices undergo conformational distortion, effectively disrupting the native, highly optimized communication network. As a result, the Y_4_R is forced to change route signals through alternative, suboptimal pathways. This structural shift is evidenced by a distinct change in the highest node degeneracy residues, THR52, VAL53, CYS94, LEU281, and HSD282. Functionally, this change in signaling pathway significantly increases the overall path length between the binding pocket (TYR101) and the functional TM6 domain (ASP289), resulting in delayed and attenuated signal propagation. The 3D structural mapping of the optimal and suboptimal signaling path on the residues across the receptor for S1 (0 mM)(left side) and S4 (110 mM)(right side) are shown in 7 B-C. The WISP analysis confirms that 5-HT induces lipid redistributions and disrupts the structural integrity of the surrounding membrane, which breaks the internal network of the receptor, and delays signal transmission without a direct, prominent contact with 5-HT which is shown in 7C. The altered signaling pathways for the intermediate concentrations (6 and 50 mM) are shown in Figure S3 of the SI.

## 3 Methods

### 3.1 Quantum Chemical Calculation

The initial chemical structure of 5-HT is generated using Avogadro and then optimized using density functional theory (DFT) with the B3LYP exchange–correlation functional and the 6-311++G(d,p) basis set as implemented in the Gaussian-09 [29, 30, 31] software package. The optimized geometry is subsequently used to generate force field parameters for all-atom (AA) MD simulations using the CHARMM General Force Field (CGenFF) [32] server.

### 3.2 System Setup

#### 3.3 Simulation Details

AA MD simulations are performed using the CHARMM36m force field [33]. The control system (S1) is energy minimized utilizing the steepest descent algorithm [34] to eliminate potential steric clashes. Subsequently, a multi-step restrained equilibration protocol is executed. Initially, a 100 ps simulation is performed in the NVT ensemble with a 1 fs time step. During this step, position restraints of 4000, 2000, and 1000 kJ/mol/nm^2^ are applied to the protein backbone, side chains, and dihedral angles, respectively, along a 1000 kJ/mol/nm^2^ restraint on the lipid molecules. The restraint strengths of the backbone, sidechain, dihedrals, of the protein and lipid heads are subsequently reduced to 2000, 1000, 400, and 400 kJ/mol/nm² respectively, to run an additional 100 ps NVT simulation. The S1 system is then transitioned to the NPT ensemble. Three successive NPT stages of 100 ps each (totaling 300 ps) are performed, with restraints progressively reduced to 1000, 500, 200, and 400 kJ/mol/nm^2^ in the first stage; 500, 200, 200, and 200 kJ/mol/nm^2^ in the second; and 200, 50, 100, and 40 kJ/mol/nm^2^ in the third for the protein and lipids respectively. Following these restrained steps, all position restraints on both the protein and the lipid molecules are completely removed. A prolonged 504.1 ns unrestrained NPT simulation is then performed to fully relax the system. Subsequent NPT equilibrations are performed until the area per lipid of the bilayer converges and attains equilibrium (data provided in the Figure S1 of the supporting information (SI). The final configuration of the trajectory is used as the initial structure of the remaining bilayers, S2, S3, and S4. The 5-HT molecules are randomly incorporated into the extracellular and cytosolic water of each bilayer to attain the desired concentration of 5-HT. Each of these newly formed 5-HT-containing bilayers is then independently energy-minimized using the steepest-descent algorithm [34]. Subsequent NPT equilibrations are performed until the area per lipid of the bilayer converges and attains equilibrium. During the NPT equilibration, a constant pressure of 1 bar is maintained using the semi-isotropic Berendsen pressure coupling method [35] with a coupling constant of 1.0 ps. Non-bonded electrostatic and van der Waals interactions are truncated at a distance of 1.2 nm, and long-range electrostatic interactions are computed utilizing the Particle Mesh Ewald (PME) method [36] with a grid spacing of 0.16 nm. Finally, production runs are performed in the NVT ensemble for all systems, with a saving frequency of 1 ps. The details of the total run lengths are mentioned in Table 1. Periodic boundary conditions are applied in all three spatial dimensions, and all the hydrogen bonds are kept constrained using the LINCS algorithm [37] with an order of 4. The temperature is uniformly maintained at 310 K utilizing the velocity-rescaling thermostat [38] with a coupling constant of 1.0 ps throughout both the equilibration and production runs. All the simulations are performed using Gromacs(2022.5)[39].

### 3.4 Analysis

All analyses are performed using the production-run trajectories. To quantify the contacts due to interactions between the receptor, membrane lipids, and serotonin (5-HT), native contact analysis is performed using the MDAnalysis package [40, 41]. Protein-lipid contacts are identified using a distance cutoff of 0.65 nm between any heavy atom of the protein and any atom of an individual lipid molecule. At each trajectory frame *t*, a lipid molecule is considered to be in contact with the protein if at least one of its atoms lies within the specified cutoff distance of any protein heavy atom. The number of distinct lipid molecules of species *L* in contact with the protein at frame *t*, denoted by *C_L_^P^*(*t*), is normalized by the total number of molecules of that lipid species, *N_L_*. The normalized protein–lipid contact fraction is subsequently calculated by averaging over all trajectory frames:

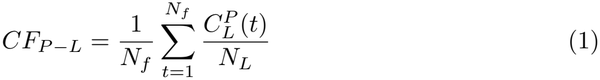

where *N_f_* denotes the total number of trajectory frames, and *CF_P−L_* represents the time-averaged fraction of lipid species *L* in contact with the receptor.

Similarly, 5-HT-lipid interactions are quantified by calculating the minimum distance between the heavy atoms of 5-HT and the atoms of individual lipid molecules. A distance cutoff of 0.65 nm is employed to identify 5-HT-lipid contacts. The number of distinct lipid molecules of species *L* contacting 5-HT at frame *t* is denoted by *C*^5*HT*^*_L_*(*t*). To account for the molecular abundance of both interacting species, the contact count is normalized by the total number of serotonin molecules (*N*_5*HT*_) and the total number of molecules of lipid species *L* (*N_L_*). The corresponding normalized contact fraction is expressed as:

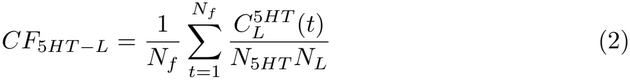

where *N*_5*HT*_ represents the total number of serotonin molecules and *N_L_* denotes the total number of molecules of lipid species *L*. The contact analyses are implemented using MDAnalysis [40, 41], supported by NumPy [42], pandas [43], and seaborn [44] libraries.

To investigate the lateral organization of the membrane and the preferential co-localization of different lipid species, pairwise lipid-lipid enrichment analysis is performed. Pairwise lipid–lipid contacts are identified using a 0.65 nm cutoff between the centers of mass (COM) of lipid molecules. The number of contacts between lipid species *i* and *j* is averaged over the production trajectory to obtain the mean number of contacts per frame, ⟨*n_ij_*⟩. The observed contact frequency is compared with the expected contact frequency under a reference model of random lipid mixing. The pairwise enrichment factor is expressed as:

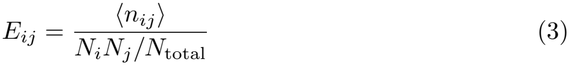

where *N_i_* and *N_j_* represent the total numbers of molecules of lipid species *i* and *j*, respectively, and *N*_total_ denotes the total number of lipid molecules in the membrane. Values of *E_ij_ >* 1 indicate preferential co-localization between lipid species *i* and *j*, whereas *E_ij_ <* 1 indicates reduced co-localization or relative avoidance.

The resulting enrichment matrix is subsequently used to construct a lipid-lipid interaction network using the NetworkX Python package [45]. Each lipid species is represented as an individual node, and an edge is established between two lipid species when their enrichment factor exceeds a threshold of *E_ij_ >* 1.2. Community detection is performed using the Louvain algorithm, which identifies groups of lipid species exhibiting stronger interconnections within the same community than with the remaining network. This network representation provides a means of characterizing changes in the lateral organization and collective association patterns of membrane lipids under different serotonin concentrations.

To further visualize the spatial redistribution and lateral organization of individual lipid species within the membrane, two-dimensional surface density distributions are calculated using custom MATLAB scripts. The lipid positions are projected onto the membrane plane, and the corresponding spatial distributions are used to generate two-dimensional density maps for individual lipid species. These maps provide a spatial representation of lipid accumulation and depletion across the membrane surface, allowing concentration-dependent changes in lateral lipid organization to be examined.

To characterize the structural organization and conformational ordering of the lipid bilayer, the acyl-chain order parameter, *S_CH_*, is calculated for individual lipid species within each leaflet using the standalone g_order analysis tool [46]. Lipid molecules are first identified and classified into distinct lipid types based on their atomic sequences and structural topologies. Subsequently, individual atoms are assigned to the corresponding lipid types, enabling the calculation of segmental order parameters for user-defined atomic selections. For systems containing explicit hydrogen atoms, the carbon-hydrogen bond order parameter is defined as:

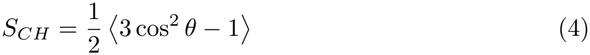

where *θ* represents the instantaneous angle between the carbon–hydrogen (C–H) bond vector and the normal to the local lipid bilayer. The angular brackets denote the temporal average over the simulation trajectory and the molecular ensemble average across equivalent lipid molecules. In accordance with the convention commonly adopted for comparison with experimental nuclear magnetic resonance (NMR) order parameters, the results are presented as the sign-inverted magnitude, −*S_CH_*. Higher values of −*S_CH_* indicate greater orientational ordering and restricted conformational freedom of the lipid acyl chains, whereas lower values indicate increased conformational flexibility and reduced chain ordering.

The macroscopic structural properties of the lipid bilayer, specifically the area per lipid (APL) and bilayer thickness, are calculated using the LiPyphilic Python package [47]. This object-oriented toolkit is developed for the investigation of lipid bilayer properties and is built upon the MDAnalysis framework [40] and other scientific Python libraries, including NumPy and SciPy [42, 48]. The APL analysis quantifies the average membrane area occupied by an individual lipid molecule, providing information about lateral packing and membrane condensation, whereas bilayer thickness characterizes the structural dimensions of the membrane along its normal direction. Both properties are evaluated over the production trajectories to examine changes in membrane packing and overall bilayer architecture upon serotonin incorporation.

Non-covalent interactions between the Y_4_R receptor and its pancreatic polypeptide (PP) ligand are identified and quantified using GetContacts [49]. To investigate how molecular communication propagates from the ligand-recognition region to functionally important regions of Y_4_R, allosteric communication pathways are analyzed using the Weighted Implementation of Suboptimal Paths (WISP) approach [50, 51], implemented through the Bio3D package [52].

For this analysis, source and sink residues are defined to characterize communication between the ligand-recognition region and the functional regions of the receptor. The source is selected as the receptor residue that is experimentally implicated in PP recognition and exhibits the highest contact frequency with the ligand in the present simulations. Tyr101 of Y_4_R, corresponding to Tyr^2.64^, is identified as a key residue involved in PP recognition [23, 27]. In addition, Tyr101 exhibits the highest contact frequency with the PP ligand in the present simulations and is therefore designated as the source node.

Asp289, corresponding to Asp^6.59^, is selected as one of the sink residues because of its established functional importance in Y-receptor ligand recognition and signal transduction [28]. Accordingly, the source–sink combinations, Tyr101-Asp289 is considered to investigate the redistribution of communication pathways under different serotonin concentrations.

For the WISP analysis, the production trajectories are first corrected for periodic boundary conditions (PBC), and the resulting trajectories are concatenated for dynamic network analysis. The protein is represented as a residue-based network, with each amino acid residue represented by its C*α* atom. The connectivity between residues is determined using a structural contact map, whereas the dynamic correlations between residue fluctuations are quantified using the dynamic cross-correlation matrix (DCCM). The PP ligand is not included as a node in the protein network.

The DCCM, *C_ij_*, quantifies the correlated motions between residues *i* and *j* and is calculated from their C*α* positional fluctuations as:

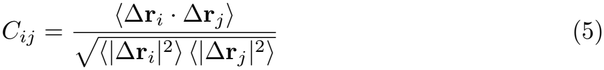

where the displacement vector of residue *i* at time *t* is defined as:

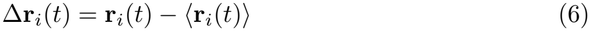

Here, **r***_i_*(*t*) represents the instantaneous C*α* position of residue *i*, and ⟨**r***_i_*(*t*)⟩ denotes its average position over the simulation trajectory. The DCCM values range from −1 to +1, where positive values indicate correlated motions, negative values indicate anticorrelated motions, and values close to zero indicate weakly correlated fluctuations.

To incorporate the dynamic correlations into the network representation, the correlation coefficients are transformed into edge lengths using a negative logarithmic transformation:

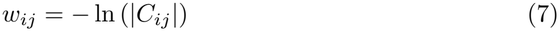

where *w_ij_* represents the effective network distance between residues *i* and *j*. Strongly correlated or anticorrelated residue pairs, for which |*C_ij_*| approaches unity, are assigned shorter edge lengths, whereas weakly correlated pairs are assigned larger edge lengths.

A binary structural contact map is generated using a 0.65 nm distance cutoff between the C*α* atoms of residue pairs. Only residue pairs satisfying this structural contact criterion and having a correlation magnitude of |*C_ij_*| ≥ 0.25 are retained in the network. This filtering procedure removes weakly correlated residue pairs and retains structurally connected residues exhibiting appreciable dynamic coupling.

The resulting contact map and DCCM are used as the primary inputs for WISP to identify the optimal and suboptimal communication pathways between the defined source and sink residues. To evaluate the convergence of the pathway analysis, the number of pathways considered is varied, and the degeneracy of key residues is monitored as a function of the total number of pathways. The analysis indicates that the degeneracy of the principal residues largely converges upon considering approximately 350 pathways.

The functional importance of individual residues in the communication network is evaluated using node degeneracy, which quantifies the frequency with which a residue appears across the computed pathways. The degeneracy of residue *i* is defined as:

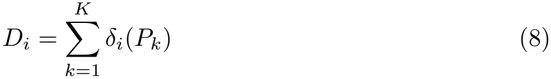

where *P_k_* represents the *k*-th communication pathway, *K* denotes the total number of pathways considered, and *δ_i_*(*P_k_*) is an indicator function defined as:

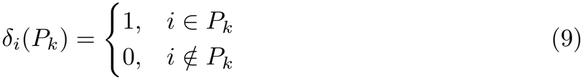

For comparison across systems, the degeneracy is normalized by the total number of pathways:

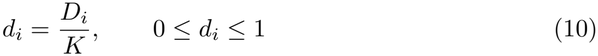

A higher normalized degeneracy indicates that a residue participates in a larger fraction of the computed communication pathways, suggesting a greater contribution to the redistribution of signal propagation through the receptor. Finally, molecular structures, intermolecular interactions, and the computed communication pathways are visualized using Visual Molecular Dynamics (VMD) [53] and PyMOL [54].

## 4 Conclusion

Serotonin (5-HT), an amphiphilic neurotransmitter, influences membrane organization through its interactions with the heterogeneous lipid environment of the brain plasma membrane (BPM). Although its conventional biological activity is primarily associated with serotonin-receptor signaling, its ability to interact with membrane lipids provides an alternative route for modulating membrane-protein function. In this study, we investigate the molecular mechanism underlying this indirect regulation using all-atom molecular dynamics simulations of the noncognate Y_4_R–pancreatic polypeptide (PP) complex embedded in a heterogeneous BPM at four different 5-HT concentrations (0, 6, 50 and 110 mM).

Our simulations reveal that 5-HT preferentially localizes at the lipid–water interface, where it remains in close proximity to the lipid headgroups rather than penetrating deeply into the hydrophobic membrane core. Importantly, the lipid association patterns of 5-HT differ from those of the embedded Y_4_R receptor. While Y_4_R maintains preferential contacts with anionic lipids, particularly PS and PIP22, along with SM, neutral 5-HT exhibits a concentration-dependent redistribution of lipid contacts. At 6 mM, 5-HT preferentially associates with zwitterionic phospholipids, particularly PE and POPC, whereas at 50 mM its interactions with SAPC and anionic lipids, particularly PS, become more prominent. At 110 mM, increased contacts with SM and CER indicate a further redistribution of its local lipid environment. These distinct association patterns demonstrate that serotonin does not simply reproduce the lipid preferences of the embedded receptor but samples different lipid populations depending on its concentration.

The pairwise lipid enrichment and interaction-network analyses further demonstrate that 5-HT induces a non-monotonic reorganization of the membrane lipid matrix. At 6 mM, several favorable lipid associations are retained, resulting in an extensively interconnected network. At 50 mM, substantial weakening and reversal of selected lipid-pair enrichments result in pronounced network simplification, with POPC and PIP2 becoming disconnected from the principal network component. Interestingly, at 110 mM, the lipid interaction architecture undergoes a distinct reorganization, in which CHOL acts as a connecting hub between different lipid-associated regions, while PIP2 establishes a new connection with PE. Thus, increasing 5-HT concentration does not produce a uniform loss of lipid connectivity but instead drives selective and concentration-dependent redistribution of lipid associations. These changes are accompanied by modifications in the lateral surface-density distributions, demonstrating that alterations in pairwise lipid interactions are reflected in the spatial organization of the membrane.

The changes in lipid organization are accompanied by substantial alterations in the physical properties of the bilayer. In particular, SM and CER, which exhibit relatively high acyl-chain ordering in the control membrane, undergo pronounced concentration-dependent reductions in their order parameters upon serotonin addition. The overall decrease in lipid ordering, accompanied by an increase in area per lipid and a reduction in bilayer thickness, indicates loosening of the lateral lipid packing and increased structural disorder. These observations suggest that the accumulation of serotonin near the lipid headgroups perturbs the organization of the surrounding lipid matrix and modifies the physical environment experienced by the embedded receptor.

Importantly, these membrane alterations are associated with changes in the structural stability of the Y_4_R–PP complex. The analysis of non-covalent interactions reveals that the protein–ligand interface undergoes concentration-dependent rearrangements, with a pronounced depletion of van der Waals contacts at 50 mM and partial recovery at 110 mM. The interaction between TYR101 of Y_4_R and LEU31 of PP, which exhibits high occupancy in the control system, is substantially weakened at intermediate serotonin concentrations and partially re-established at the highest concentration. However, this recovery does not fully restore the native interaction pattern, indicating that the receptor–ligand interface adopts an altered structural arrangement in the presence of serotonin.

Furthermore, the Weighted Implementation of Suboptimal Paths (WISP) analysis reveals that these structural changes are accompanied by a redistribution of intraprotein signaling pathways. In the absence of serotonin, communication from the PP-binding residue TYR101 towards the functional residue ASP289 follows a coordinated pathway involving specific transmembrane and linker residues. At elevated serotonin concentration, the principal signaling residues undergo redistribution, and the communication pathway becomes elongated and adopts alternative, less direct routes. This reorganization suggests that perturbations originating within the surrounding lipid matrix can propagate towards the receptor’s internal communication network, potentially influencing the transmission of ligand-associated conformational information.

Since serotonin is predominantly protonated under physiological aqueous conditions and its protonation equilibrium within a compositionally complex membrane may be influenced by the local physicochemical environment, the neutral form [14] represents a deliberate modeling assumption rather than a definitive description of membrane-associated serotonin, warranting further investigation of how protonation state influences lipid association and membrane-mediated receptor regulation. Collectively, our findings provide an atomistic explanation of how a membrane-active neurotransmitter can influence a noncognate GPCR through concentration-dependent lipid redistribution, membrane structural disorder and reorganization of receptor-associated signaling pathways, without requiring direct interaction with the receptor–ligand complex. By establishing a connection between lipid–lipid association networks, membrane physical properties, receptor–ligand interactions and intraprotein communication, this study highlights the lipid matrix as an active participant in GPCR regulation. These findings extend the understanding of membrane allostericity and suggest that targeting the lipid environment may offer an additional strategy for modulating GPCR-associated cellular signaling.

## Supporting information

Area per lipid of all system, Radial Distribution Function of ARG139, ASP289 and all lipid head groups; Get Contact analysis of protein residue,

## Supplementary information

The data supporting this article have been included as part of the ESI.

## Acknowledgements

S.P is thankful to IITJodhpur HPC facility for computing facilities.

## Author Contribution

SP: System Setup, running simulations, data curation, formal analysis, investigation, methodology, software, writing—original draft preparation. PS: data curation, formal analysis, software. AD: conceptualization, project administration, resources, supervision, validation, and editing.

## Ethics approval and consent to participate

This article does not contain any studies with human participants or animals performed by any of the authors

