## Supplementary material for "Neutral 5-HT Alters Noncognate GPCR Communication Network via Membrane Allostericity and Disorder": Area per lipid of all system, Radial Distribution Function of ARG139, ASP289 and all lipid head groups; Get Contact analysis of protein residue,

E-mail: ananya@iitj.ac.in


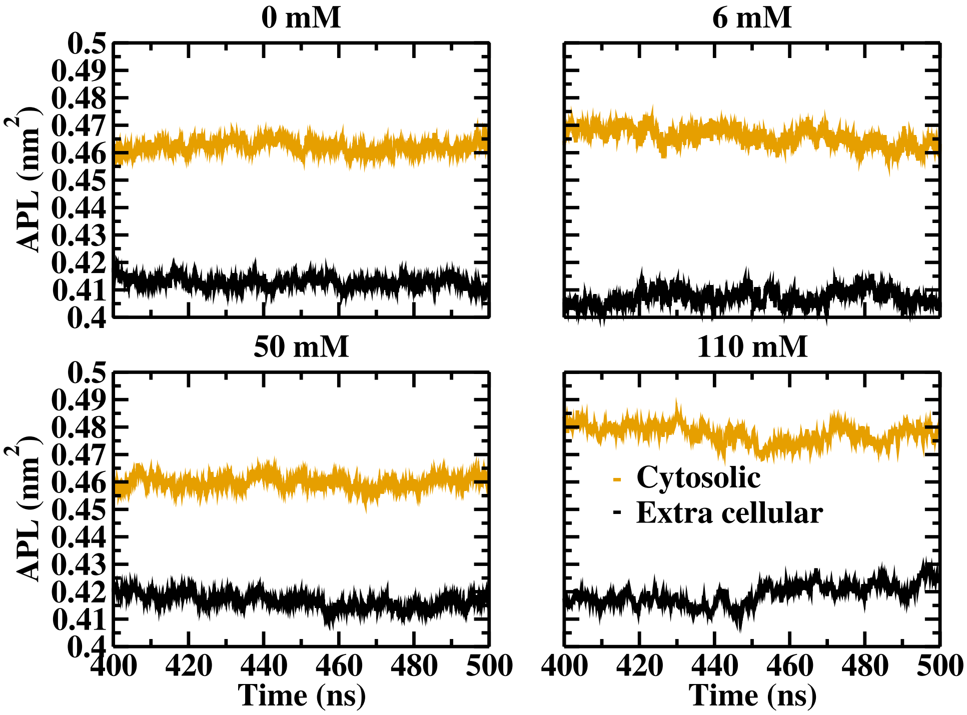


Figure S1: Convergence of Area per lipid of last 100 ns of npt-equilibration run which shows that all the systems are well equilibrated.

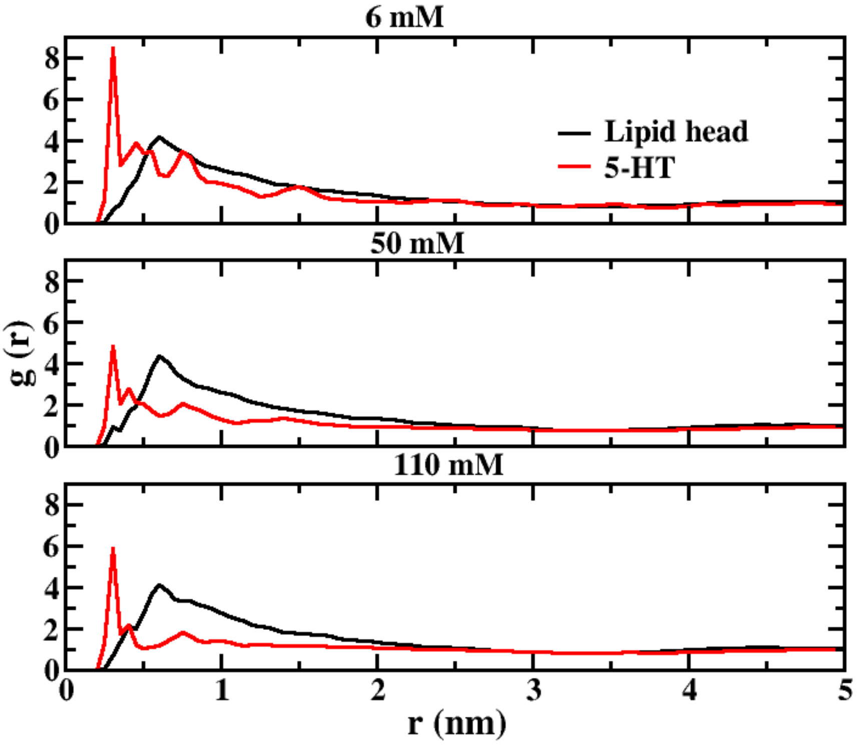


Figure S2: Radial distribution function of all lipid heads and 5-HT with respect to lipid heads. This shows that 5-HT acts as a spacer between the lipid heads

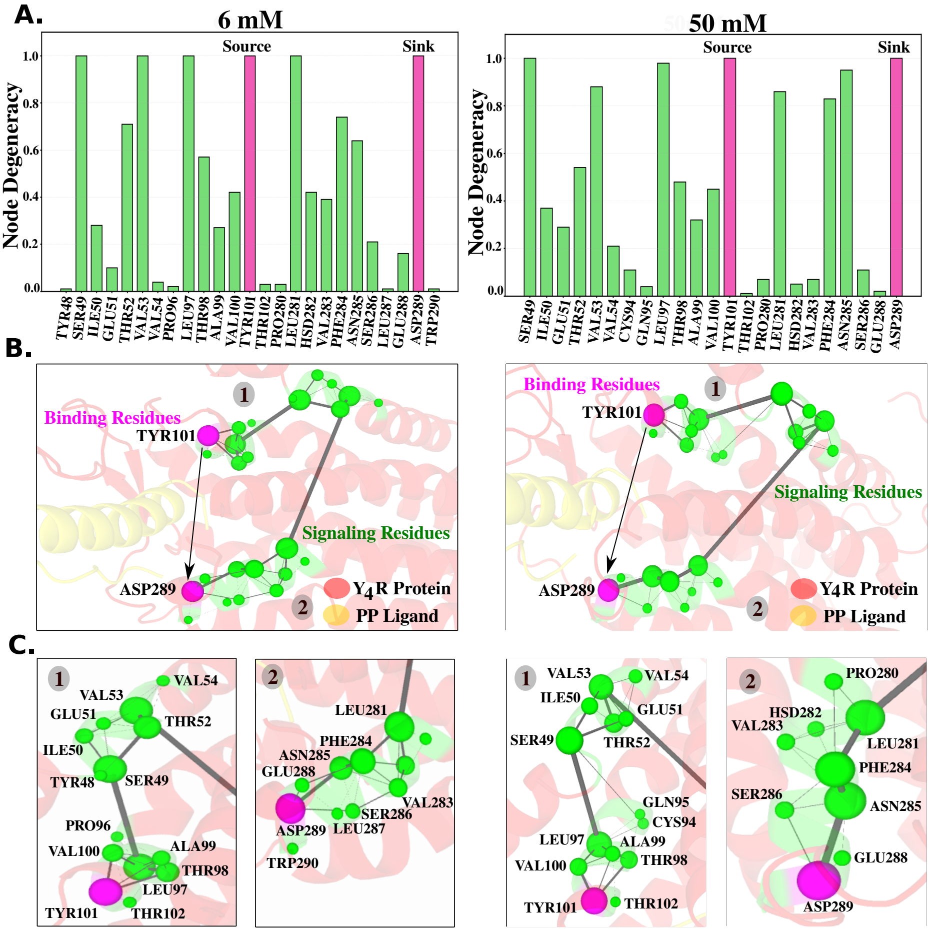


Figure S3: 5-HT induced reconfiguration of the allosteric signaling pathway in the $Y_4R$-PP complex.(A) Residue-wise node degeneracy profiles at 6 mM and 50 mM 5-HT concentrations, highlighting key residues involved in signal propagation between the source (TYR101) and sink (ASP289). High degeneracy nodes indicate frequently utilized residues along the shortest communication pathways. (B) Iillustrating the dominant routes connecting binding residues (magenta) to the signaling residues (green) within the $Y_4R$-PP. (C) Enlarged views of the two important communication branches (labeled 1 and 2), depicting residue-level connectivity and pathway clustering. These pathways reveal how the concemtration of 5-HT modulates the signal transmission across the transmembrane domain, with noticeable differences in pathway distribution and residue participation between 6 mM and 50 mM systems.
